# Influenza virus H3N2 nucleoprotein evolution adapted RNA binding to increase viral RNA synthesis

**DOI:** 10.64898/2026.12.21.775892

**Authors:** Kimberly R. Sabsay, Carla Lourens, Dirk Eggink, Adam S. Lauring, Aartjan J.W. te Velthuis

## Abstract

Since its emergence as a pandemic H3N2 influenza A virus (IAV) in 1968, mutational drift and adaptation have resulted in new strains that have caused seasonal epidemics. Previous studies of IAV associated specific adaptations with immune evasion, host receptor binding, and an increase in IAV replication complex activity. In the replication complex, mutations in the RNA polymerase PB1 subunit and the viral nucleoprotein (NP) have been identified as key drivers of improved RNA synthesis. While the IAV RNA polymerase has been relatively well studied, how adaptive mutations in NP alter the activity of the viral replication complex is still poorly understood. We therefore investigated the evolution of H3N2 NP using molecular dynamics, biochemical analyses, and IAV mini-genome assays. Our in silico and biochemical analyses reveal that between 1968 and 2016 the flexibility at the NP-NP interaction interface and the NP-RNA binding affinity decreased. We find that this change was driven by NP mutation P423S, and that this mutation was sufficient to confer an increase in RNA synthesis to the 1968 replication complex in cell culture. Overall, these findings reveal how adaptive mutations in IAV NP not only contribute to immune evasion but also stimulate viral RNA synthesis.

## Introduction

The 1968 influenza A virus (IAV) pandemic was caused by a novel H3N2 strain that emerged following reassortment between a descendent of the pandemic 1957 H2N2 virus and an emergent H3 avian virus (1–3). The 1968 pandemic IAV marked the first recorded instance of H3N2 subtype circulation in humans (3). Since its emergence, H3N2 viruses have continued to circulate in the human population, causing annual epidemics and public health concerns (2).

As H3N2 strains circulated, mutations accumulated due to seasonal drift and evasion of adaptive immune responses. To date, research has primarily focused on investigating the evolution of the IAV hemagglutinin (HA) and neuraminidase (NA) proteins, because of the direct link between the HA- and NA-coding gene segments in receptor binding, antibody and vaccine efficacy, and reassortment (4–8). However, a recent evolutionary analysis of the other H3N2 genes revealed ongoing evolution at the amino acid level as well as transient RNA level in the three genes that encode for the RNA polymerase subunits (PA, PB1, and PB2) and the NP encoding gene since 1968 (9, 10). Analysis of the RNA polymerase subunit mutations showed a significant increase in polymerase activity and viral growth across isolates spanning five decades (9). Subsequent experiments showed that the PB1 and NP gene segments contributed most to the observed increase in RNA polymerase activity. While the role of PB1 in activity of the replication complex is relatively well understood, a mechanistic understanding of how amino acid mutations in NP change the activity of the replication complex is less well known.

IAV genome segments are bound by a double-helical coil of NP in the context of a ribonucleoprotein (RNP) (**Figure 1**). Each NP consists of three domains: a head domain, a body domain, and a tail-loop (11). These structural elements contribute to the two main functions that NP has in IAV replication and transcription: RNA binding and oligomerization. The RNA binding function of NP is mediated by a positively charged groove that wraps around the NP molecule, allowing each NP molecule to bind ∼24 nt. When the NP molecules oligomerize, part of the RNA-binding groove is located at the interface between adjacent NP. The tail-loop plays a critical role in establishing the primary NP-NP oligomeric interactions, while additional residues mediate secondary NP-NP interactions that are critical for forming the double-helical organization of the RNP.

**Figure 1:**
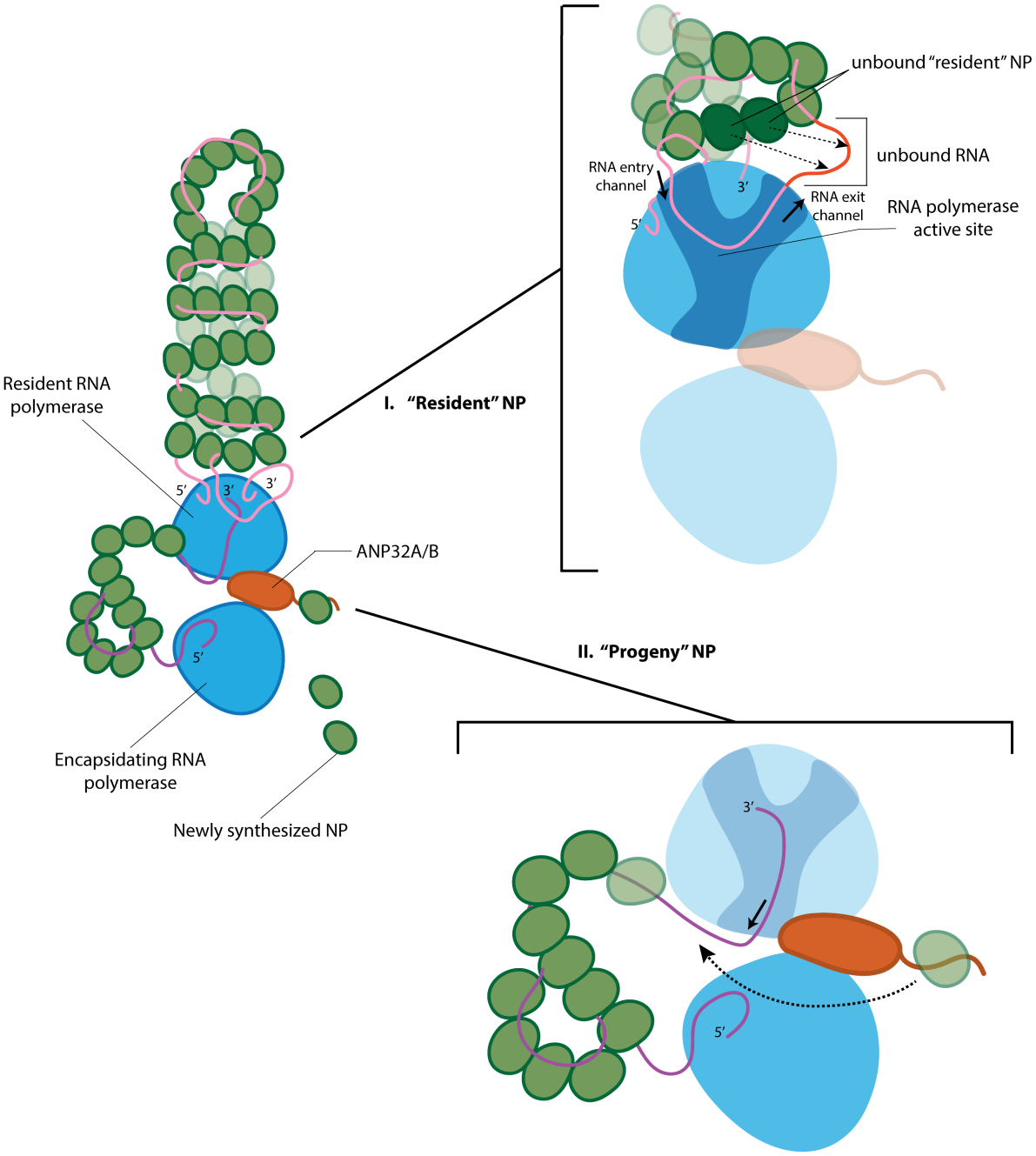
The states and roles of IAV NP during RNA synthesis. During RNA synthesis, NP (green) has a main role as “resident” NP in the RNP (**I**). These NP molecules bind the body of the viral RNA template (vRNA or cRNA; pink) while the RNA polymerase binds to the conserved 5’ and 3’ promoter ends. During RNA synthesis, the RNA polymerase pulls the template RNA into the active site to produce a product RNA (purple). If the product RNA is a replication product, the emerging 5’ terminus binds an encapsidating RNA polymerase. This RNA polymerase is bound to the resident RNA polymerase through host factor ANP32A or B (red/orange). ANP32A/B also recruits newly synthesized NP molecules to encapsidate the replication product. During this process, NP has a role as “progeny” NP (**II**). Dotted arrows indicate the direction of NP binding to RNA. Solid arrows indicate the direction of RNA movement in the RNA polymerase.

During active IAV replication (**Figure 1**), NP is a relatively dynamic molecule that exists in two states: (I) in the “resident” state a given NP is complexed with the RNA template and two other NPs within an RNP, while in the (II) “progeny” state, a monomeric NP is recruited to a growing strand of nascent RNA (**Figure 1**). The “resident” NP state is also relevant for IAV transcription. Importantly, the two states involve different protein interactions and require different forms of flexibility from the NP molecule. The process of forming an RNP in state II involves recruitment of the monomeric NP through ANP32A/B, a flexible host protein, and cooperative RNA binding and homo-oligomerization. In contrast, state I can be split into two stages. In the first, a “resident” NP dissociates from the template RNA, likely through interactions with the RNA polymerase surface and NTP incorporation driven translocation. During dissociation, the NP thus resides in a transiently restricted orientation through interactions with neighboring NP molecules, the surface of the RNA polymerase, and the template RNA. In the second stage, the “resident” NP needs to reassociate with the template RNA, while remaining part of the chain of NP molecules in the RNP. The RNA that must be bound is extruded from the RNA polymerase as an exposed loop of which one end is effectively tethered to the exit channel and the other end to a neighboring “resident” NP molecule. The inherent flexibility between neighboring NPs, which is partly determined by the NP tail-loop, thus likely affects the efficiency of RNA unbinding and rebinding, and some of its residues may be under selection pressure to modulate these processes in different host environments.

A previous NP evolution analysis found links between mutations and thermal stability as well as immune evasion (12). To study how mutations in NP impact the functions of NP as well as the activity of the IAV replication complex, we investigated the impact of the NP adaptive mutations on the function of NP in the IAV RNP. Comparison of the 1968 and 2016 NPs revealed changes in RNA binding and oligomerization. Subsequent molecular dynamics (MD)-based analyses highlighted mutation P423S as a potential driver of the observed changes in RNA binding and oligomerization. Subsequent biochemical experiments and cell-based IAV RNA synthesis assays confirmed the impact of the P423S mutation on the functions of NP as well as its role in the activity of the IAV replication complex.

## Results

### Purification of H3N2 NP

To study the functional difference between the 1968 and 2016 H3N2 NP proteins, we cloned codon-optimized open reading frames (ORF) into *E. coli* expression vectors and optimized NP over-expression using an IPTG range of 0 to 0.5 mM. Maximum NP over-expression was achieved at 0.14 mM IPTG. We next purified the H3N2 NPs through the following steps: (1) lysis by sonication, (2) His-Trap HP purification with a 2 M NaCl and 5 mM ATP wash step, (3) buffer exchange, (4) Heparin HP ion-exchange, and (5) concentration to > 10 µM. The quality of the purified NPs was analyzed by SDS-PAGE and Coomassie blue staining (**Figure 2A**), RNase contamination assays (**Figure 2B**), western blot analysis (**Figure 2C**), and size exclusion chromatography (**Figure 2D**).

**Figure 2:**
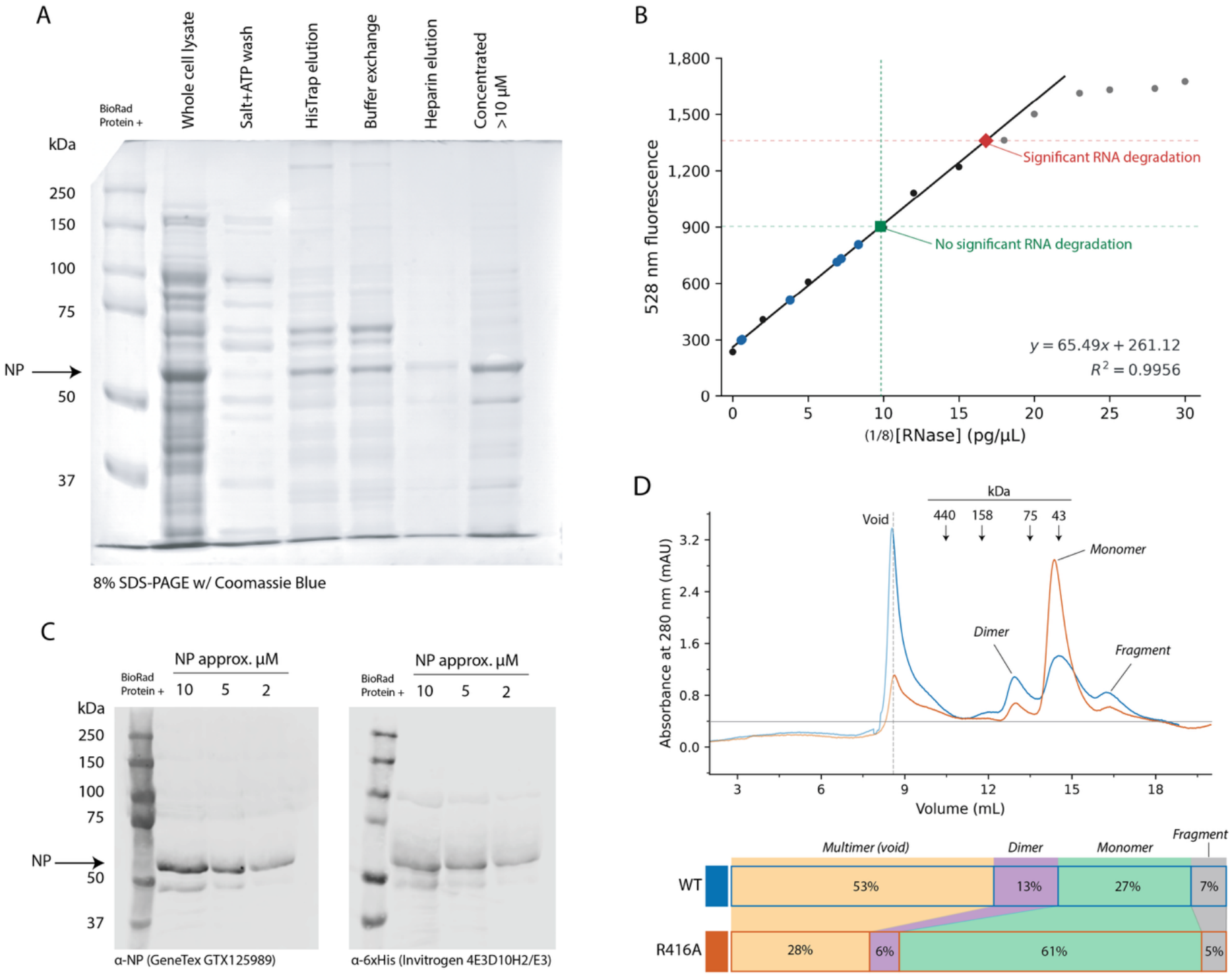
Purification of H3N2 NP. (**A**) SDS-PAGE analysis of a 1968 H3N2 WT NP purification showing overexpression and removal of major contaminants prior to size exclusion chromatography. Marker lane indicates BioRad Protein Plus size standard. (**B**) RNase contamination assay based on RNaseAlert^TM^ substrate. The RNase A standards were used to quantify RNase levels between 0 and 15 pg/µL (black dots and fit line). Signal saturation occurred above 20 pg/µL (grey dots). Diluted NP preps obtained prior to the salt and ATP wash step contained RNase contamination around 15.8 pg/µL and showed significant degradation of fluorescently labeled ssRNA (red diamond). NP preps after the salt and ATP wash step had lower RNaseAlert^TM^ signals and did not show significant degradation of the fluorescent labeled ssRNA as analyzed by denaturing PAGE (green square). We therefore used 10 pg/µL RNase in the RNaseAlert^TM^ assay as the maximum cut-off for our purifications. Blue dots denote RNase contamination levels in the final NP preps used in the subsequent biochemical analyses. (**C**) Western blot analysis of 1968 H3N2 WT NP prep dilutions and their detection with an NP antibody (left) and a 6x-Histag antibody (right). (**D**) Chromatogram for 1968 H3N2 NP WT (blue) and the R416A mutant NP (orange). The void volume likely contains larger multimers or NP aggregates, because the R416A mutation significantly increased the population of monomers and decreased the population of multimers. The gel filtration was performed using a Superdex^TM^ 200 Increase 10/300 GL column and calibrated with Cytiva protein standards (sizes denoted by arrows).

The high-salt and ATP wash during the HisTrap purification step solved two main issues. First, without this wash step, a ∼100 kDa contamination band remained, consistent with e.g. endogenous aceE contamination. Endogenous chaperone proteins, like aceE, can bind to hydrophobic patches on the purification resin, and these interactions can be destabilized using high salt, whereas ATP hydrolysis results in a conformational change that stimulates release of a hydrophobic binding partner. Secondly, without the wash step, we noticed RNA degradation during initial RNA binding assays. To quantify the amount of RNase contamination, we used RNaseAlert^TM^ substrate (IDT), a fluorescence plate reader, and RNase A standards ranging from 0 to 30 pg/µL (**Figure 2B**). We found that the fluorescence signal of the 20 pmol substrate saturated at RNase concentrations greater than 20 pg/µL. We therefore used standards of 0-15 pg/µL RNase A to fit the calibration curve (**Figure 2B**). In preps without the high-salt and ATP wash, the amount of RNase contamination was ∼15.8 pg/µL at 1:8 dilution, or ∼126.8 pg/µL undiluted. With the wash step, no significant RNA degradation was observed in RNA binding assays (**Figure 2B**, green square). In the RNaseAlert^TM^ assay, this equated to signals below 10 pg/µl RNase at 1/8 dilution.

To remove charged protein contaminants as well as any co-purifying RNA, we used a heparin ion-exchange, since NP is a highly basic protein, with a theoretical pI of ∼9.4. As shown in **Fig. 2A**, the heparin column removed most remaining contaminants except a ∼50 kDa signal that was confirmed to be NP (expected mass ∼58 kDa) using western blot analysis with an NP and a His-tag antibody (**Figure 2C**). These purifications were concentrated into storage buffer at >10 µM and confirmed to contain less RNase than our defined cut-off (**Figure 2B**, blue points).

Since RNA-binding and oligomerization are intricately linked functions, it is possible that an increase in oligomerization flexibility could impact RNA binding. To decouple RNA-binding from oligomerization as best we could, we generated expression constructs containing the R416A “monomeric” mutation for both 1968 and 2016 NP. Both NP wildtype (WT) and NP mutant proteins were purified as described above and subsequently analyzed using size exclusion chromatography. A comparison of the H3N2 1968 WT and R416A monomeric mutant showed that the R416A mutation increased the monomeric NP population in solution from 27% in WT to 61% in R416A (**Figure 2D**). We therefore concluded that the R416A mutation does not fully disrupt NP-NP interactions in the 1968 H3N2 context. Additional mutations (e.g., E339A and/or S165D) could improve monomeric behavior (13, 14), but we cannot exclude that multiple mutations may confound biological differences between the 1968 and 2016 NPs. We therefore opted to continue with the WT and R416A mutants for our RNA binding analysis.

### The 2016 H3N2 NP shows reduced RNA-binding compared to 1968 H3N2

To measure the ability of H3N2 NP to bind RNA, we first used fluorescence anisotropy and electrophoretic mobility shift assays (EMSAs). Using the R416A mutants of the 1968 and 2016 NPs, and an unstructured 30-nt long FAM-labeled RNA template, we found that there was a slight decrease in binding affinity (0.439 vs 0.556 µM) and a notable difference in apparent cooperativity (**Figure 3**). The latter observation was consistent with the size exclusion chromatography analysis (**Figure 2D**) and implied that the R416A was insufficient to fully disrupt NP-NP interactions. However, there is the possibility that the 30-nt long template provided sufficient room to allow two NP molecules to bind simultaneously, or to stabilize NP-NP interactions through the surface of the body domains (15, 16). Moreover, the FAM group could have led to the formation of a varied population of NP-RNA molecules with differently sized gaps between the FAM molecule and first bound nucleotide, which would affected anisotropy measurements (17).

**Figure 3:**
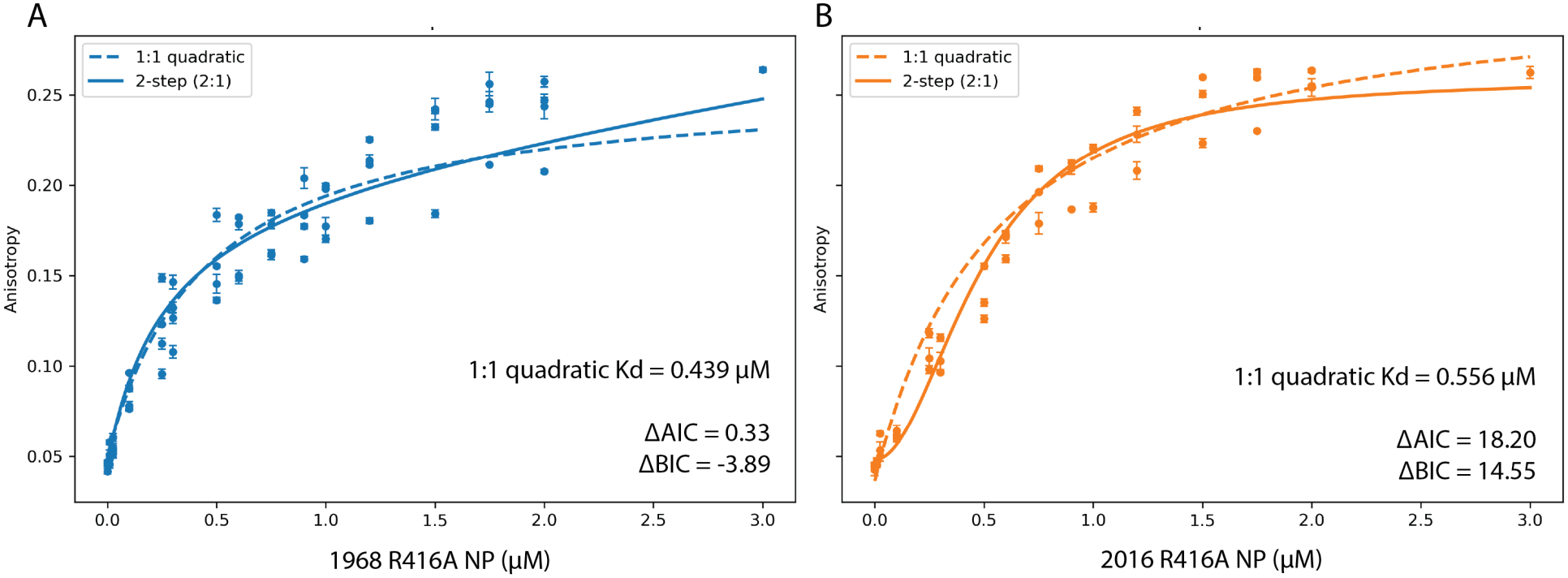
Anisotropy binding curves for 1968 and 2016 R416A NP. (**A**) 1968 R416A NP binding curve with 5 nM U30FAM. Replicate curves were performed on separate days with fresh purification stocks each time (n=4). The data fits a standard 1:1 quadratic binding curve with an apparent Kd of 0.439 µM. Fitting the data to a 2-step curve results in both ΔAIC and ΔBIC < 2 suggesting there is no strong evidence of 2-step binding. (**B**) 2016 R416A NP binding curve with 5 nM U30FAM. Replicate curves were performed on separate days with fresh purification stocks each time (n=3). The data fit to a standard 1:1 quadratic binding curve yields an apparent Kd of 0.556 µM. Unlike 1968 R416A NP, fitting the 2016 R416A NP data to a 2-step curve results in both ΔAIC and ΔBIC > 10 suggesting there is strong evidence of 2-step binding.

Since the R416A mutation and the fluorescence anisotropy measurements did not yield conclusive insight into the difference between the 1968 and 2016 NPs, we next used electrophoretic mobility shift assays (EMSAs) to capture differences in RNA binding and oligomerization by the WT NPs. To minimize the inherent differences between native polyacrylamide gels and run conditions, comparisons were only made between different titrations run on the same gel. The RNA-binding comparison between the 1968 WT and 2016 WT NPs showed that while the 1968 NP bound the RNA to saturation earlier than the 2016 NP, the saturation (plateau) between the NP was also different (**Figure 4A**). In addition, we noticed that the formation of different NP-RNA complexes varied greatly between the two NPs, with the 2016 NP showing slower migrating NP-RNA complexes relative to the 1968 NP, suggesting differences in the oligomerization equilibrium. Overall, the 1968 NP had a higher apparent RNA binding affinity across three independent repeats, as determined by the fraction of ssRNA bound (**Figure 4B, Figure S1**). However, due to the large variation in NP-RNA complex formation and the inherent difference in NP oligomerization, we did not calculate Kd values based on the EMSA data. This result is consistent with the anisotropy measurements suggesting a slight decrease in RNA-binding affinity from 1968 to 2016.

**Figure 4:**
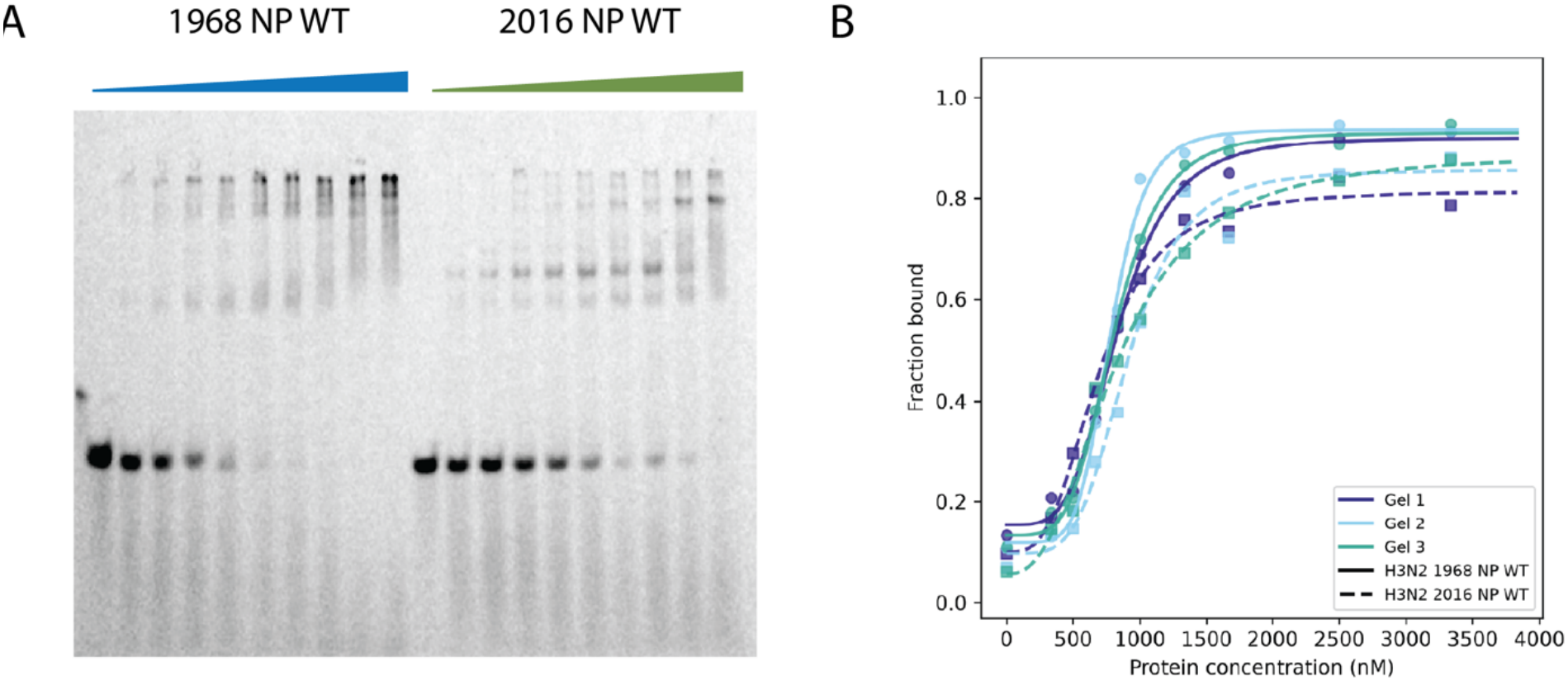
EMSA RNA-binding curve comparisons. (**A**) Comparison between 1968 NP WT versus 2016 NP WT binding to U30-FAM. A representative EMSA gel is shown. (**B**) Computed binding curves of three EMSA gels. *See* **Figure S1** *for replicate gels.* Solid lines marked with circles represent 1968 NP data, while dotted lines marked with squares represent 2016 NP data.

### Modeling the structural evolution of H3N2 NP

The above data suggested that the 1968 and 2016 NPs have greatly different RNA binding and oligomerization properties. To analyze which adaptive mutation(s) confers this change, we analyzed the evolution of the NP protein sequence and structure. To this end, we first obtained eight NP sequences from IAV isolates between 1968 and 2016 from the NCBI database as described previously (9) (**Table S1**). Sequences were aligned and analyzed to generate a table containing the amino acid mutations present in each isolate/year (**Table S2**). The NP mutations recorded between 1968 to 2016 occur throughout the entire NP sequence and structure, with no clear bias toward a particular domain or region (**Figure 5A**). Of the mutations identified, the majority occur between 1993 and 2003, and most (23 out of 30) persist. However, five mutations revert to the original 1968 amino acid, and these were not further considered in our structural analysis below.

**Figure 5:**
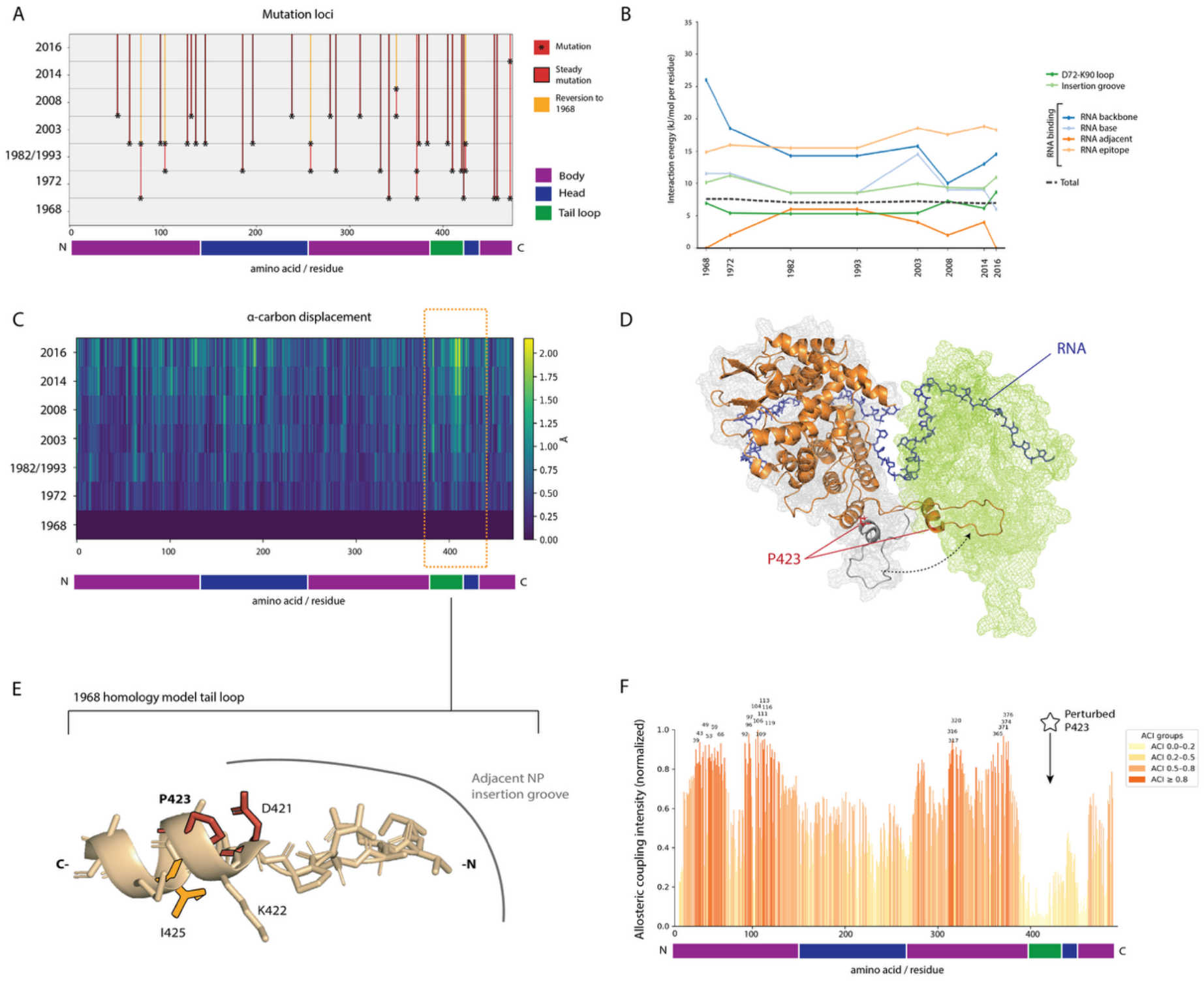
Modeling the H3N2 NP structural evolution *in silico*. (**A**) Graph of amino acid mutations with asterisks indicating the year and location of each mutation in the NP domains. Line colors indicate whether a mutation persisted through 2016. The NP structural domains are illustrated below the x-axis (body domain in purple, head domain in blue, and tail loop in green). (**B**) Intra-NP residue interactions calculated by the RING algorithm. (**C**) The ɑ-carbon displacement (in Å) relative to the 1968 initial starting model is depicted for each model year with yellow bars denoting residues of largest displacement. The structural domains of NP are illustrated as in panel A. The region of greatest displacement is highlighted by a dashed orange box. (**D**) EM structure of NP bound to RNA in an RNP (PDB: 9BWZ). The EM structure map was used as a template to align two molecules of the 1968 H3N2 NP homology model. Each NP monomer model is depicted as a mesh surface (gray and green), while the RNA from the EM structure is represented as sticks in dark blue. The EM-resolved structure of the left NP is depicted in orange cartoon format aligned to the gray NP monomer model. The movement of the tail loop that likely occurs upon oligomerization is illustrated for the left NP, where the gray tail loop belongs to the monomeric model and the orange tail loop are the resolved residues from the EM structure, located within the insertion groove of the adjacent NP. The P423 residue is highlighted in red. (**E**) The tail loop of the 1968 NP homology model with mutated residues depicted in red and the reversed mutation (I425) in orange. (**F**) Allosteric interaction coupling intensities (ACI) plotted along the amino acid sequence when perturbing residue P423 in the 1968 model. ACI values >0.80 correspond to potential long-distance interactions resulting from a change in P423. The main structural domains of NP are illustrated as in panel A.

At the time of study, the only H3N2 influenza NP structure publicly available was the A/Northern Territory/60/1968 R416A mutant (PDB 7NT8). However, this PDB consisted of two separate models and lacked multiple residues. These characteristics made this structure suboptimal for MD simulations. On the other hand, the A/WSN/1933 (H1N1) IAV NP structure (PDB 2IQH) consisted of one contiguous, nearly complete model. Given the structural homology among influenza NPs and the fact that the 1968 H3N2 NP gene was reassorted from the H1N1 subtype (11, 18), we decided to use the more complete A/WSN/1933 (H1N1) structure to create a homology-model of the A/Northern Territory/60/1968 NP to use as starting structure (19). The N-terminal residues (1–20) were not modeled due to inherent disorder and their absence from the A/WSN/1933 structure. The overall global model quality estimate (GMQE) for the 1968 NP homology model is 0.71. We next performed energy minimization on this NP starting structure using the steepest descents algorithm until Fmax < 1000 kJ/mol to ensure that bond angles and sterics were physically reasonable prior to starting the *in silico* evolution.

To simulate the first step of structural NP evolution, the set of identified amino acid mutations relative to 1972 (**Figure 5A; Table S2**) was incorporated in a stepwise manner into the 1968 structure model (20). Next, the now mutated 1968 structure was energy minimized and equilibrated to both temperature and pressure. A final MD simulation of 20 ns was performed with GROMACS to capture any changes in residue dynamics associated with the inserted mutations (**Figure S2**). The resulting structure was defined as the 1972 representative structure and template for the next round mutations. This process of *in silico* mutation and energy minimization was repeated until a final 2016 structure was modeled (**Figure S2**). This final structure thus represented over 50 years of amino acid level mutation and a total of 140 ns of MD. Given that the mutations incorporated into these structures are few, 20 ns was chosen as a reasonable computational expense to capture any residue-level structural adjustments over the 8 rounds of “evolution”.

To ensure that the resulting changes in the structure could be correlated to the mutations rather than MD simulation artifacts, a tangential null *in silico* evolution was run, where the initial 1968 NP structure was taken through the same pipeline without amino acid mutations. Each 20 ns timestep in the null simulation thus corresponds to one control time point. It is important to note that the exact timing of each mutation cannot be accurately determined from the phylogenetics data available. The mutations thus present changes that became fixed in the population and transient mutations or intermediates of epistatic mutation pairs were likely not captured and are therefore not represented in our simulations.

### Analysis of the structural evolution of H3N2 NP

To analyze the impact of the mutations on the NP structure following MD, we performed a principal component analysis (PCA). The PCA showed that PC1 captures 54% of the total structural variance of the modeled NP evolution (**Figure S3**). Furthermore, we observed a strong monotonic drift along PC1 (p=0.0004) in the simulated evolution, while the null trajectory showed baseline equilibrium without significant monotonic drift (p=0.475) (**Figure S3**). This indicated that the modeled H3N2 NP evolution captured some of the impact of the mutations on the NP structure.

During IAV replication, NP binds RNA and oligomerizes. To analyze the putative impact of the mutations on these two functions, we first calculated the interaction energy for residues involved in NP-RNA binding as well as the total internal NP interaction energy (**Figure 5B**). This analysis showed that the total interaction energy within NP decreased 7% over time, indicating a small loss that could be solely explained by evolutionary drift (21–23). The null trajectory internal energy showed no decrease in interaction energy (**Figure S4**). Analysis of the well annotated NP-RNA interaction domains revealed fluctuations over the years, except for a prominent decrease in interaction energy among the RNA backbone-binding residues, suggesting an increase in flexibility in these residues. The increased flexibility could lower the thermodynamic trough associated with the formation of NP-RNA complexes. To analyze the evolution of the oligomerization domains, we plotted the ɑ-carbon displacement across the entire NP structure over the simulated timepoints (**Figure 5C**). We found that the NP tail loop (residues 402-428), which is a structural element that one NP inserts into the insertion groove of an adjacent NP, shows a large amount of directed movement. These data suggested that in addition to altering RNA binding, the NP mutations may affect NP oligomerization.

To better understand the impact of the NP mutations on NP oligomerization, we aligned the 1968 NP model to a recent EM structure of NP bound to RNA in an RNP context, focusing on two adjacent NP molecules (PDB: 9BWZ) (**Figure 5D**). Since our model is monomeric in nature, the tail loop domain is incorrectly positioned for oligomerization (pointing down and away from the neighboring NP). Overlaying the EM-resolved residues (orange cartoon, Figure 5D) back onto the NP model (grey mesh, **Figure 5D**) the correct position of the tail loop can be observed, inserted into the adjacent NP (green mesh, **Figure 5D**). The range of flexibility and movement of the tail loop can thus be observed as the transition from the grey tail loop to the orange tail loop upon oligomerization (denoted by the dashed arrow, **Figure 5D**). The ɑ-helix at the C-terminal end of the tail-loop functions as an anchor or hinge in this directed movement (we will call this helix the hinge below). The hinge consists of several (semi) conserved residues: 420, 422, and 425 (425 mutates once before reverting to the 1968 residue). Flanking these conserved residues are two residues that become mutated relative to 1968: D421E and P423S (**Figure 5E**). The first mutation, D421E, theoretically lengthens the side chain that points inward toward the NP core. The second mutation, P423S, is located at the end of the alpha helix. By removing the “helix-breaking” proline, the rotational constraint of the hinge may be relieved, allowing the hinge to be more flexible. In line with this observation, perturbation of the P423 residue in the 1968 NP model results in a bias in the allosteric coupling intensity (ACI) towards the body domain (**Figure 5F**) (24). Together these observations suggest that P423 may affect the flexibility of NP oligomerization as well as allosteric interactions in the secondary oligomerization interface (through the body domain), which in turn may impact RNA binding. Although not observed in IAV adaptation, flexibility-inducing mutations of neighboring residues, such as K422, may have similar effects.

### Biochemical analysis of P423S

To better understand the effect of the P423S mutation on oligomerization, the P423S mutation was inserted using site-directed mutagenesis in the H3N2 1968 expression plasmid. After purification of the mutant, we compared the RNA binding properties of 1968 P423S relative to 1968 WT and 2016 WT in triplicate (**Figure 6**). The EMSAs showed that 1968 WT bound RNA to saturation earlier than 1968 P423S (similar to 1968 versus 2016 WT, **Figure 4**), but formed a similar pattern of RNA-NP complexes as 1968 P423S (**Figure 6A**). Over three replicates, 1968 P423S showed a 33% decrease in apparent binding affinity compared to 1968 WT. This finding is interesting as residue 423 has not been reported to directly bind to RNA, thus implying that the mutation indirectly lowers the RNA binding affinity. The comparison between 1968 P423S and 2016 WT showed that 2016 WT bound RNA with a slightly lower affinity than 1968 P432S (**Figure 6B**). We however note that the two NPs had a different RNA-NP complex pattern.

**Figure 6:**
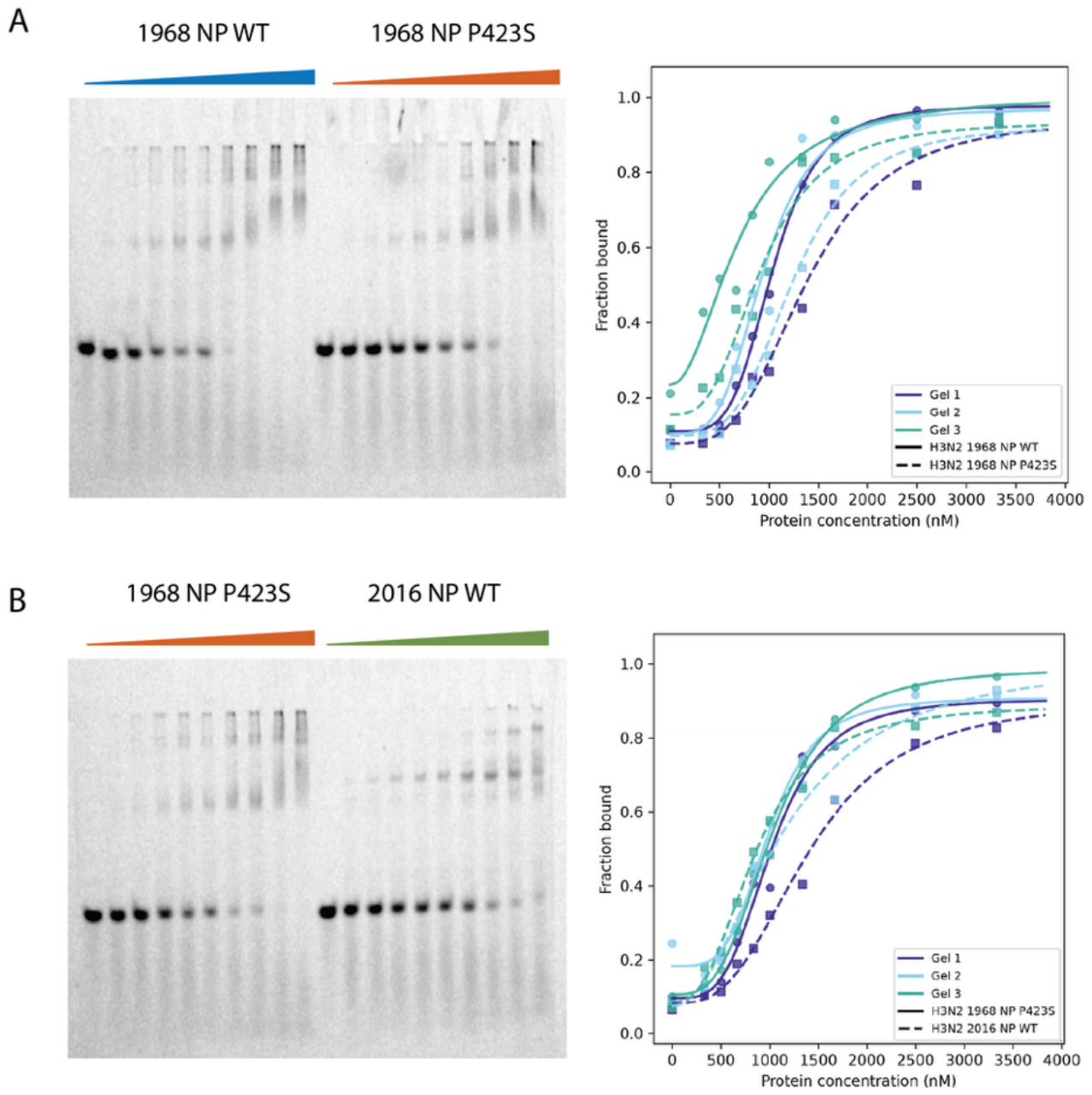
P423S EMSA comparisons. (**A**) Comparison between the 1968 WT and the 1968 P423S NP binding to U30-FAM. A representative EMSA gel is shown on the left and the binding curves of triplicates plotted on the right. See **Figure S5** for replicate gels. (**B**) Comparison between the 1968 P423S and 2016 WT binding to U30-FAM. A representative EMSA gel is shown on the left and the binding curves on the right. See **Figure S6** for replicate gels.

### 1968 NP P423S drives activity increase in mini-genome assay

Our above results indicate that the P423S mutation indirectly affects RNA binding. To confirm that the RNA binding effect of the single P423S mutation can contribute to the previously observed increased activity of the RNA polymerase complex (9), we performed mini-genome assays using a viral RNA template encoding firefly luciferase, comparable to the previously published studies. We found that in the context of the 1968 RNP complex, the P423S mutation alone increased the firefly luciferase signal ∼10-fold (**Figure 7**). A similar increase was observed when we introduced mutation K422A, which mutates the residue next to P423S in the hinge, which we predicted to also impact NP-NP interactions or RNA binding due to the conferred increase in flexibility. When we introduced a reciprocal S423P mutation in the 2016 NP and transfected this into our mini-genome assay, we observed a ∼2.5-fold reduction in firefly luciferase signal. Western blot analysis confirmed that NP expression levels were similar among the conditions tested, while primer extension analysis of the vRNA levels indicated that the firefly luciferase activity correlated with the steady-state vRNA levels in the minigenome assay (**Figure 7**). Together, these results indicate that mutation of the NP tail-loop hinge region affects viral RNA synthesis, and that the observed P423S mutation has, at least in part, contributed to the previously observed increase in RNA polymerase activity of the H3N2 replicase.

**Figure 7:**
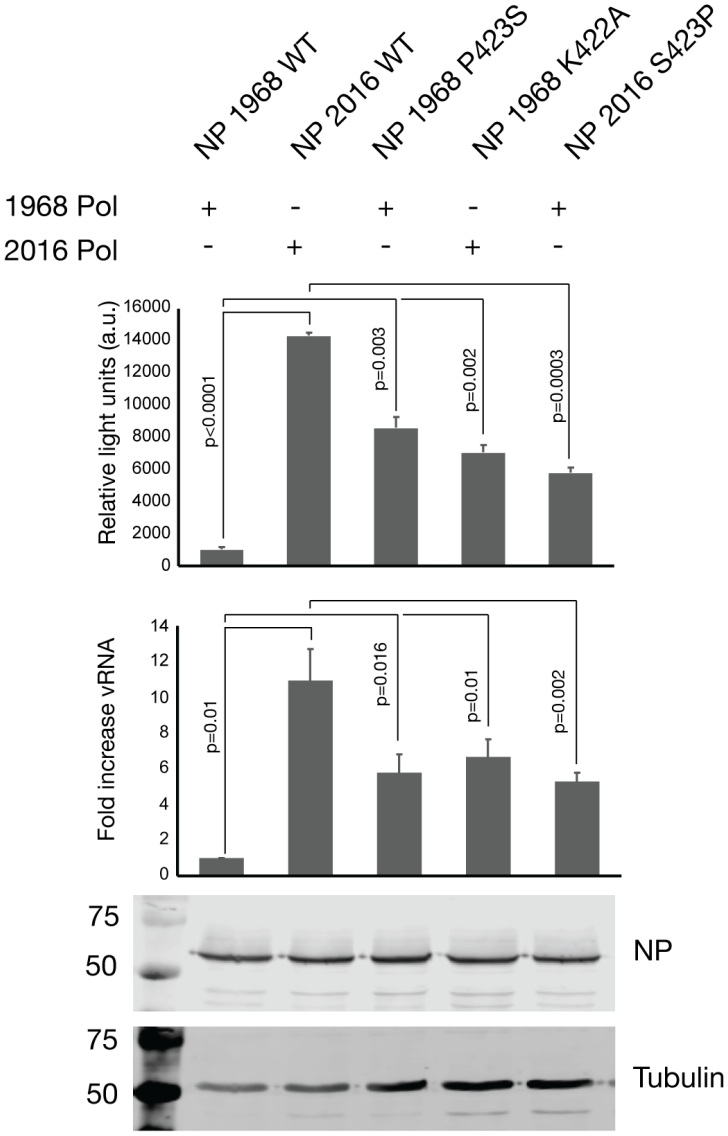
Effect of NP mutations in mini-genome assays. HEK293T cells were transfected with a plasmid expressing a model vRNA encoding a firefly luciferase open reading frame. Activity of the 1968 or 2016 RNA polymerase is correlated with the measured luciferase signal (top graph). vRNA levels were analyzed by primer extension and normalized to the 5S rRNA level. NP expression was analyzed by western blot using tubulin as loading control. P values were calculated using one-way ANNOVA. Error bars indicate mean of 3 independent biological repeats.

## Discussion

The ongoing evolution of seasonally circulating viruses is a fascinating illustration of back-and-forth adaptation between the virus and host. Since the 1968 pandemic, the H3N2 IAV subtype has remained a dominant annual epidemic threat. In one study, H3N2 was estimated to have infected an estimated 19% of the population between 1968 and 2015 (3, 25). One consequence of the antigenic evolution of H3N2 is the reduction in HA receptor binding, although there has not been a corresponding decrease in infection rates (4). Other studies have found that RNA polymerase activity has increased from 1968 to 2016, which may compensate for the decrease in receptor binding (9). The mechanistic contribution of the mutations that drive the increase in RNA polymerase activity have not yet been analyzed in detail.

Our results show that a P423S mutation in the H3N2 NP played a key role in the evolution of the replication complex and contributed to the increase in activity (**Figure 7**). The RNA binding comparisons illustrate a difference in RNA binding between 1968 and 2016 WT and between 1968 WT and 2968 P423S (**Figures 4 and 6**). The decrease in RNA binding is an equilibrium measurement taken *ex vivo* and may not accurately reflect the binding affinity during active replication/transcription. In addition, our measurements do not capture native phosphorylation effects or other host protein interactions, which may also affect NP function or explain the contribution of the other adaptive mutations in NP. Another study has already reported on the role of adaptive mutation on T-cell epitope evasion and the thermal stability of NP.

How can the P423S contribute to RNA polymerase function (**Figure 6**) in light of the roles of NP in the RNP (**Figure 1**)? NP-NP binding can be simplified as a peg and hole model, in which the tail loop and insertion groove represent the peg and hole, respectively. During RNP formation, the peg possesses a range of angular flexibility from its base, which we above identified as the “hinge”. The molecular collision between two “progeny” NP molecules during RNP formation is likely highly organized by ANP32B. Since ANP32B already provides angular flexibility, the advantage of a flexible tail loop would likely be minimal. However, in a pre-formed RNP complex, “resident” NP molecules reside in an oligomeric state and are bound to viral RNA, like beads on a string that have a linkage between them. This linkage limits the movement of the NP molecules. In this context, an increase in flexibility between each “resident” NP could facilitate dissociation of an NP from RNA for replication/transcription by the RNA polymerase. In fact, there are two main stages where “resident” NP molecules may modulate RNA polymerase activity: (1) prior to template entry and RNA unbinding, and (2) after template exit and RNA rebinding (**Figure 1**). Using the beads on a string analogy, with a rigid linkage between the beads, the string (i.e., RNA) must “search” for the binding groove (i.e., NP) during rebinding at the exit channel. With a more flexible linkage between the beads, both the string and the beads-on-the-string can sample the binding space to increase the probability of reassociation. In contrast, during dissociation at the entry channel, the RNA-bound NP interacts with the surface of the RNA polymerase between the entry and exit channels, adding favorable interactions to aid in RNA dissociation. Given that these interactions restrict the physical orientation of the “resident” NP, an increase in flexibility of the linkage between NP molecules may not offer a significant kinetic advantage. Overall, this hypothesis is consistent with the P423S mutation indirectly decreasing RNA binding and improving RNA polymerase activity. We hope that our analysis contributes our understanding of IAV evolution.

## Materials and methods

### Molecular dynamics

MD was performed using GROMACS with the charmm27 force field and a cubic tip3p water box neutralized with NaCl ions. The 1968 H3N2 polymerase system consisted of 2,228 protein residues, 223,649 water residues, and 1,319 ion residues. The total system was energy minimized to Fmax < 1000 kJ/mol in 2420 steps (step size of 0.0001). The system equilibration was performed in two steps. The NVT ensemble (canonical, where number of simulated particles (N), simulated volume (V), and simulated temperature (T) are kept constant) was performed first at 310.15 K for 100,000 steps (100 ps) using velocities from the Maxwell distribution. The temperature stabilized to an average of 309.83 K +-1.9 K. The NPT ensemble (isothermal-isobaric, where N, pressure (P), and T were kept constant) was performed subsequently for 200,000 steps (200 ps). The density stabilized to the expected value of tip3p water (∼1000 kg/m^3^) while the pressure maintained a +/-100 bar fluctuation. The production simulation was then performed using a time step of 0.002 ps (2 fs) and run for 10,000,000 steps (20 ns). Periodicity or protein drift within the box was accounted for using *trjconv* tools and the relative structural stability of the protein was calculated using *rms* tools. The final structure coordinates were taken from the trajectory and opened in ChimeraX for amino acid substitution according to the evolution table (**Table S2**). The Dunbrack rotamer library was used for residue swapping and the highest probable orientation of bond angles was selected. After all appropriate residues were mutated, the structure was saved as a pre-simulation structure. The MD process was repeated: energy minimization, two step temperature and pressure equilibration, completed with a 20 ns production simulation.

### Residue interaction networks

The final coordinates of each year were extracted to be analyzed for internal residue interactions. The Residue Interaction Network Generator (RING) was used to extract interactions within the protein structures into network files (79). Cytoscape^TM^ was used to view the network files and to filter through important domains (80). The evolution of the internal structure and resulting total system interaction energy was mapped through the years.

### Allosteric Coupling Intensity

To probe the allosteric interactions within a protein structure, software from the Dokholyan lab was compiled to run calculations off-server (81).

### Experimental construct design

The H3N2 NP sequence accession numbers and nBLAST isolate match results are listed in **Table S3**. NP sequences were cloned into the pET151b expression vector (Addgene) with Gibson assembly and verified by full plasmid sequencing (IDT or Plasmidsaurus). Monomeric mutants (R416A) of each year were created by back-to-back site directed mutagenesis (SDM) of the pET151b-NP clone. The 1968 P423S mutant, the 2016 S423P mutant, and the 1968 K422A mutant were similarly created with SDM. All mutated plasmids were verified by sequencing. The validated plasmids were subsequently transformed into T7 Express *E. coli* cells (New England Biolabs). Single colonies were selected and grown at 37°C overnight in 5 mL LB culture medium with 100 µg/mL ampicillin. Glycerol stocks (10% glycerol in LB) were preserved at -70°C and used for subsequent overnight cultures.

### H3N2 NP expression

Ten mL of overnight culture in LB (from glycerol stock) was added to 1 liter of fresh 2x YT media (RPI) and incubated at 37°C 200 rpm for 2.5 hours (until OD600 was between 0.4-0.6). Expression was induced with a final concentration of 0.14 mM IPTG (Alkali Scientific) and the culture incubated overnight at 16°C 180 rpm. The cultures were split into two 500 mL batches, pelleted by centrifugation and frozen at -70°C if not immediately used for purification.

### H3N2 NP purification

The following purification protocol was optimized for IPTG-induced pET-151b WSN NP T7 *E. coli* and validated for all H3N2 NP WT, R416A, and P423S constructs. To start, a 500 mL expression pellet was thawed on ice overnight. Fresh purification buffers were prepared the day of purification. The pellet was resuspended in 10 mL cold lysis buffer (300 mM NaCl, 50 mM Tris, 20 mM imidazole, 100 mM NDSB201, 5 mM β-ME, 5 mM MgCl_2_, pH 7.4) supplemented with 1 mM PMSF (RPI) until homogenous. The cells were lysed by sonication on ice in 10 second pulses on/off 12 times. The samples were centrifuged at 4000 x g 4°C for 30 minutes. The supernatant was transferred to a new tube and pulled through a 32-gauge needle three times to shear any remaining nucleic acid and decrease viscosity. The lysate was centrifuged again for 15 minutes. The final supernatant (clarified lysate) was then filtered through 0.22 µm sterile syringe ɑ-PES filters (Whatman) and kept on ice.

The following purification steps were conducted at 4°C. A fully stripped and recharged 5 mL HisTrap HP column (Cytiva) was equilibrated with 4 column volumes (CV) of lysis buffer at 2.5 mL/minute. The clarified lysate was then added to the column and washed with 4 CV lysis buffer followed by 4 CV high-salt and ATP (2 M NaCl, 50 mM Tris, 20 mM imidazole, 5 mM β-ME, 5 mM MgCl_2_, 5 mM ATP, pH 7.4) wash buffer. NP was eluted off the column with elution buffer (300 mM NaCl, 50 mM Tris, 250 mM imidazole, 5 mM β-ME, 5 mM MgCl_2_, pH 7.4) and collected in a 15 mL fraction. The sample was immediately diluted in 35 mL heparin binding buffer (100 mM NaCl, 50 mM Tris, pH 7.4) to decrease the imidazole concentration. The sample was then buffer-exchanged by filter centrifugation to remove imidazole with an Amicon centrifugal filter unit (Millipore-Sigma, MWCO 10 kDa). The diluted HisTrap elution fraction was added 15 mL at a time. Centrifugation steps were 20 minutes each at 4000 x g and were repeated until the remaining sample volume was concentrated 10x. The final volume (5 mL) was diluted to 10 mL in heparin binding buffer. A freshly washed and recharged 5 mL Heparin HiTrap HP column (Cytiva) was equilibrated with 4 CV heparin binding buffer. The 10 mL buffer exchanged HisTrap elution fraction was loaded to the HiTrap column and washed with 6 CV heparin binding buffer. The final purified NP was eluted with a high salt elution buffer (2 M NaCl, 50 mM Tris, pH 7.4). The HiTrap elution fraction was then buffer exchanged with a fresh centrifugal filter unit into storage buffer (25 mM HEPES, 300 mM NaCl, 10% glycerol, pH 7.4) for storage at -70°C.

Aliquots of each purification step were saved and run on an SDS-PAGE gel, western blotted with ɑ-NP and ɑ-6xHisTag primary antibodies (independently) and stained with Coomassie Blue to verify purification was successful and clean. NP concentration was determined with a BCA assay performed in triplicate alongside BSA standards (Pierce, Thermo Fisher Scientific). Pure NP samples were diluted and tested for RNase contamination with 20 pmol RNaseAlert^TM^ substrate (Invitrogen) before conducting sensitive RNA-binding assays.

### Size exclusion chromatography

SEC was performed on an AKTA Pure coupled to a Superdex^TM^ 200 Increase 10/300 GL column at 4°C (Cytiva). The column was washed with 4 CVs MQ water and equilibrated with 4 CVs 0.22 µm filtered SEC buffer (50 mM Tris-HCl, 300 mM NaCl, 10% glycerol, pH 7.4) before sample loading. A standard protein ladder mix (93 µM ovalbumin, 40 µM conalbumin, 25 µM aldolase, 0.68 µM ferritin; Cytiva) was prepared from 20 mg/mL stocks in a total of 120 µL buffer. A void control was prepared with Dextran Blue (Cytiva) at 1.0 mg/mL 120 µL buffer. Calibration of the column was performed with the standard mix followed by the void control. The standard curve was calculated from the known MW of the standard proteins with an R^2^ = 0.96. Samples were injected in 200 µL volumes and peak fractions were collected by an auto-fractionator and verified with western blot for ɑ-NP. The MW of each elution peak was calculated with the previously defined standard curve.

### Electrophoretic mobility shift assay

Native 1.5 mm 8% polyacrylamide (BioRad) protein gels with 10% glycerol were prepared fresh and pre-run (empty) in 0.5X TBE at 4°C for 60 minutes. A working dilution of U30-(3’ 6FAM) (IDT) of 2 µM was prepared on ice and kept protected from light exposure. Each reaction was supplemented with 1.0 mM EDTA to chelate divalent ions and prevent any residual RNase activity. A final concentration of 200 nM RNA was titrated with purified NP from 0 to 3250 nM. The reaction mixtures were incubated at room temperature (RT) for 5 minutes. The gel was run at 80 volts for 3-4 hours at 4°C on a stir plate and imaged on a fluorescent gel-imager with the Cy2 channel. Band intensities were quantified with proprietary image analysis code and normalized to the intensity of the full lane.

### Fluorescence anisotropy

Fluorescence anisotropy measurements and binding curves were conducted on the FLS1000 from Edinburg Instruments in a 16F sub-micro quartz fluorometer cell with a 10 mm pathlength (Hellma). 5 nM U30-(3’ 6FAM) ssRNA (IDT) was excited by a 495 nm laser at 20°C with a 6.0 nm bandwidth. Measurements were collected (by PMT) in 1 nm steps from 510 to 530 nm with a dwell time of 1.0 second and quantified at 520 nm. All measurements were performed in technical triplicates. Binding curves for both proteins (1968 R416A NP and 2016 R416A NP) were measured at least three separate times with independent purification preps. Data was analyzed in python and fit to both quadratic and sigmoidal binding models.

### IAV polymerase activity/mini genome assay

The coding region of the 1968 and 2016 H3N2 NP genes were cloned into the pPPI4 expression vector using In-Fusion Snap Assembly (Takara Bio). The desired substitutions, for 1968 K422A and P423S, and S423P for 2016, were introduced using Q5 Site Directed Mutagenesis (SDM) Kit (New England Biolabs). Polymerase activity was measured using a mini genome assay based on an RNA polymerase I (Pol I) driven plasmid that encodes the IAV segment 8 non-coding region and a firefly luciferase open reading frame, essentially as described previously (59). Transcription of the firefly luciferase vRNA template by the IAV RNA polymerase complex is required for mRNA production and firefly luciferase translation. Firefly luciferase activity provides a functional readout of the complex’s transcriptional capacity. To account for variations in transfection efficiency and sample processing, cells were co-transfected with a *Renilla* luciferase (RL) internal control plasmid (pRL, Promega).

To perform mini genome activity assays, human HEK293T cells were seeded one day prior to transfection in 24 well plates. For assay, a plasmid mixture containing 100 ng of the FF reporter, 100 ng of each of the PB2, PB1, PA and NP expression plasmids, and 10 ng of pRL were transfected using Opti-Mem containing Lipofectamine 2000 (Invitrogen) at a DNA-to-reagent ratio of 1:3. After a 20-minute incubation at room temperature, the resulting complexes were added to the cells. After 24 hours post-transfection, luminescence was quantified using the Dual-Luciferase Reporter Assay System (Promega) on a Synergy LX platreader (BioTek).

To measure vRNA and protein levels, cells were lysed in either Trizol or 4x Laemmli buffer. RNA was extracted using chloroform extraction and isopropanol precipitation, and subsequently analyzed by primer extension as described previously (26). For protein expression analysis, proteins were separated using 8% SDS-PAGE and immobilized on a 0.45 µm nitrocellulose membrane (GE healthcare). The membranes were incubated in blocking buffer (PBS, 0.2% Tween-20, 5% milk (RPI)) for 1 h, washed 3x with PBST (PBS, 0.2% Tween-20), and then incubated with the primary antibody diluted in blocking buffer for approximately 16 h at 4 °C. As primary antibodies, we used rabbit anti-NP (GTX125989, Genetex) and rat anti-tubulin (MCA776, Serotec). Binding of the primary antibodies was detected using 1:10,000 diluted secondary LI-COR antibodies anti-rabbit IRDye 800CW (926-32211) and anti-rat IRDye 680RD (926-68076) in blocking buffer. Fluorescent signals were detected using an Odyssey DLx scanner (LI-COR) after 3 washes in PBST.

## Funding

This manuscript is the result of funding in whole or in part by the National Institutes of Health (NIH). It is subject to the NIH Public Access Policy. Through acceptance of this federal funding, NIH has been given a right to make this manuscript publicly available in PubMed Central upon the Official Date of Publication as defined by NIH. This work was supported in part by NIH grants DP2 AI175474 (to AJWtV) and R01 AI170520 (to A.L.)., and a Gordon and Betty Moore Foundation award (to K.R.S.). The funders had no role in the study design, data collection and analysis, decision to publish, or preparation of this manuscript.

## Competing interests

The authors declare no competing interests.

## Author contributions

KRS, CL, and AJWtV performed experiments. DE contributed reagents. KRS, AL, and AJWtV obtained funding. KRS and AJWtV wrote the manuscript. All authors approved the manuscript.

## Data availability

Raw data are available via 10.5281/zenodo.25028373.

## Notes

### Competing Interest Statement

The authors have declared no competing interest.

