## Supplemental figures and tables for "Influenza virus H3N2 nucleoprotein evolution adapted RNA binding to increase viral RNA synthesis"

[*]Address correspondence to: ksabsay@princeton.edu or aj.te.velthuis@princeton.edu

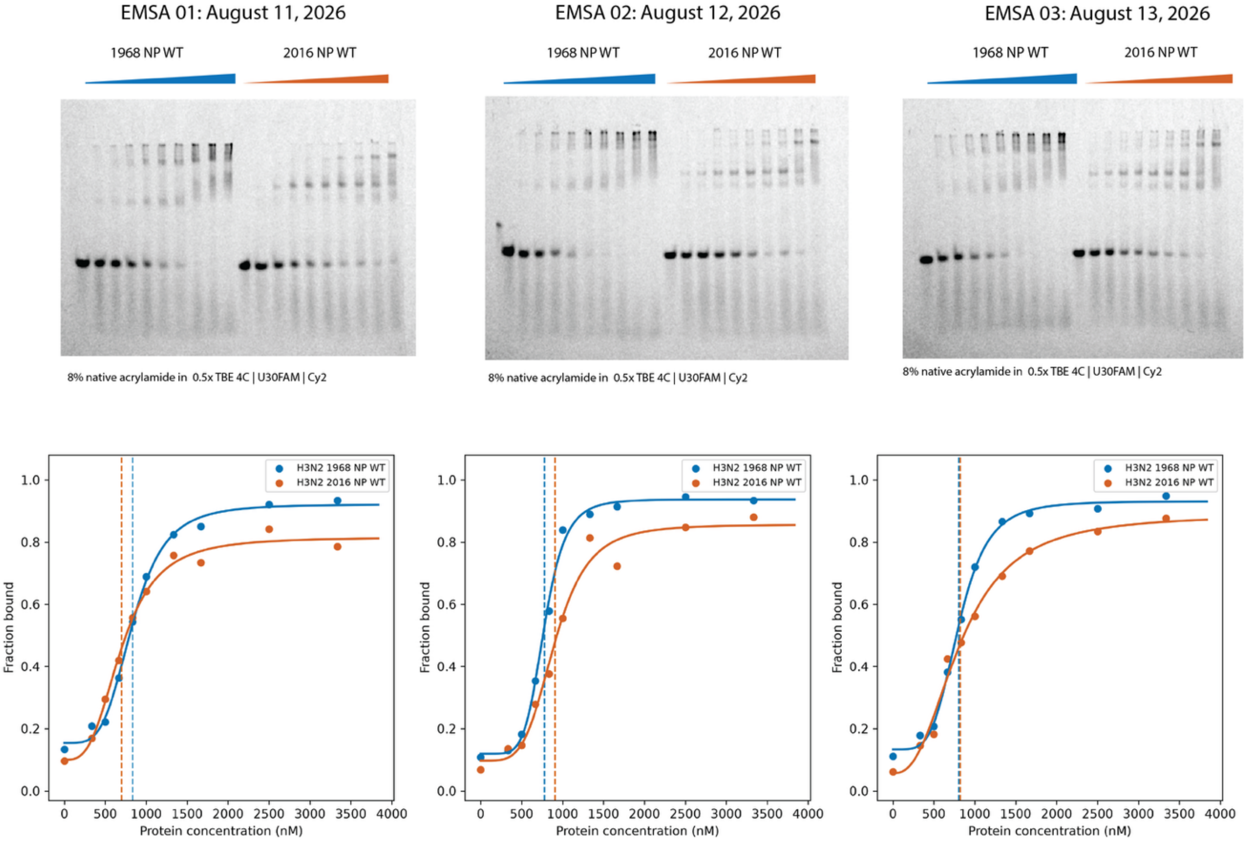


**Figure S1: EMSA replicates for 1968 NP WT versus 2016 NP WT**.

| **Year** | **Strain/isolate** | **NP Accession** |
| --- | --- | --- |
| 1968 | *Northern Territory/60/1968*<br>**NCBI: 370128** | CY011123 |
| 1972 | *Bilthoven/21793/1972*<br>**NCBI: 936109** | CY077821 |
| 1982 | *Netherlands/233/1982*<br>**NCBI: 936116** | CY114440 |
| 1993 | *Netherlands/179/1993*<br>**NCBI: 936114** | CY112608 |
| 2003 | *Netherlands/213/2003*<br>**NCBI: 877503** | HQ166053 |
| 2008 | *Netherlands/377/2008*<br>**NCBI: 1086962** | CY113016 |
| 2014 | *Louisiana/14/2014*<br>**NCBI: 1731334** | KT837340 |
| 2016 | *Brisbane/224/2016*<br>**NCBI: 2043718** | CY255188 |

**Table S1: Sequence accession information**

| Residue | 1968 | 1972 | 1982 | 1993 | 2003 | 2008 | 2014 | 2016 |
|---|---|---|---|---|---|---|---|---|
| NP 52 | Y | Y | Y | Y | Y | **H** | H | H |
| NP 65 | R | R | R | R | **K** | K | K | K |
| NP 77 | K | **R** | R | R | **K** | K | K | K |
| NP 98 | K | K | K | K | **R** | R | R | R |
| NP 103 | K | K | **R** | R | **K** | K | K | K |
| NP 127 | D | D | D | D | **E** | E | E | E |
| NP 131 | A | A | A | A | A | **S** | S | S |
| NP 136 | M | M | M | M | **I** | I | I | I |
| NP 146 | T | T | T | T | **A** | A | A | A |
| NP 186 | V | V | **I** | I | I | I | I | I |
| NP 197 | I | I | I | I | **V** | V | V | V |
| NP 239 | M | M | M | M | M | **V** | V | V |
| NP 259 | L | L | **S** | S | **L** | L | L | L |
| NP 280 | V | V | V | V | V | **A** | A | A |
| NP 286 | A | A | **S** | S | S | S | S | S |
| NP 312 | V | V | V | V | V | **I** | I | I |
| NP 334 | N | N | **H** | H | H | H | H | H |
| NP 343 | V | **L** | L | L | L | L | L | L |
| NP 351 | K | K | K | K | K | **R** | **K** | K |
| NP 373 | A | **T** | **N** | N | N | N | N | N |
| NP 375 | E | E | E | E | **G** | G | G | G |
| NP 384 | R | R | R | R | **G** | G | G | G |
| NP 406 | I | I | I | I | **T** | T | T | T |
| NP 411 | A | A | **T** | T | T | T | T | T |
| NP 421 | D | D | **E** | E | E | E | E | E |
| NP 423 | P | **S** | S | S | S | S | S | S |
| NP 425 | I | I | **V** | V | **I** | I | I | I |
| NP 456 | M | **V** | V | V | V | V | V | V |
| NP 459 | Q | **R** | R | R | R | R | R | R |
| NP 473 | N | **T** | T | T | T | T | T | **A** |

**Table S2: Amino acid evolution of the H3N2 influenza NP protein from 1968 to 2016**

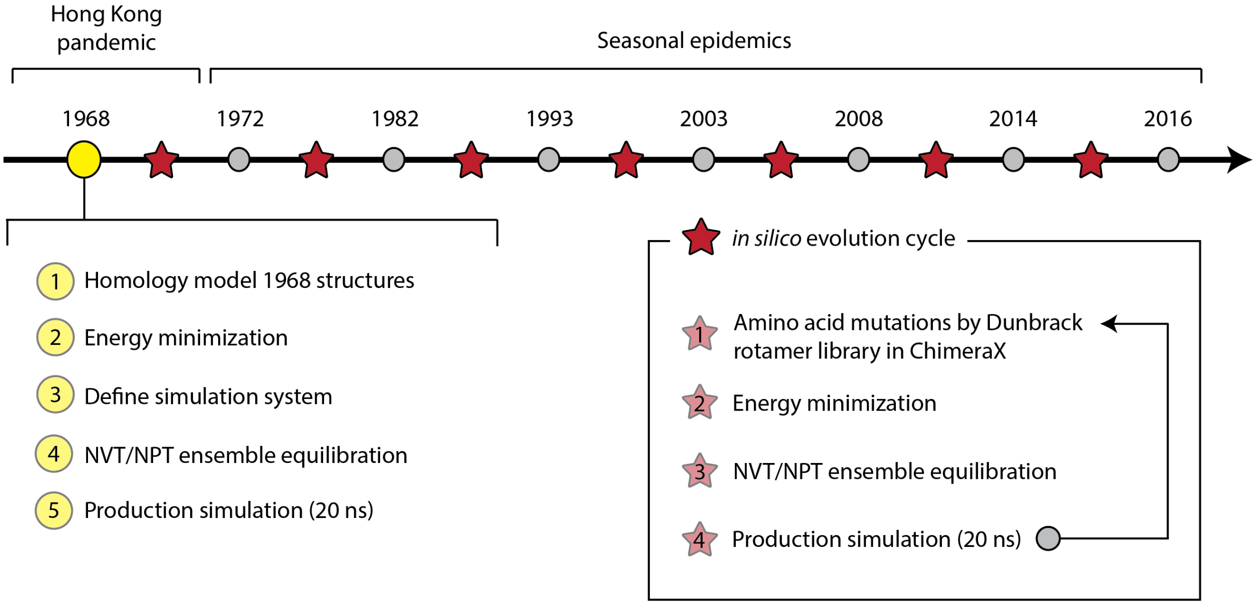


**Figure S2:** The initial starting structure (yellow dot) for the H3N2 IAV NP evolution was modeled with SWISS-EXPASY using the H1N1 A/WSN/1933 influenza NP (PDB ID 2IQH) and the A/Northern Territory/60/1968 (NCBI: 370128) sequence. The terminally missing residues (1-20) are not modeled due to their inherent disorder. The overall global model quality estimate (GMQE) was 0.71. The initial structure was then energy minimized and equilibrated to temperature and pressure followed by the first production simulation step of 20 ns. Each evolution cycle involved incorporating the appropriate amino acid mutations from the Dunbrack rotamer library in ChimeraX followed by another round of energy minimization and equilibration. The process was repeated until all mutations were incorporated, and the final 2016 model was simulated for 20 ns.

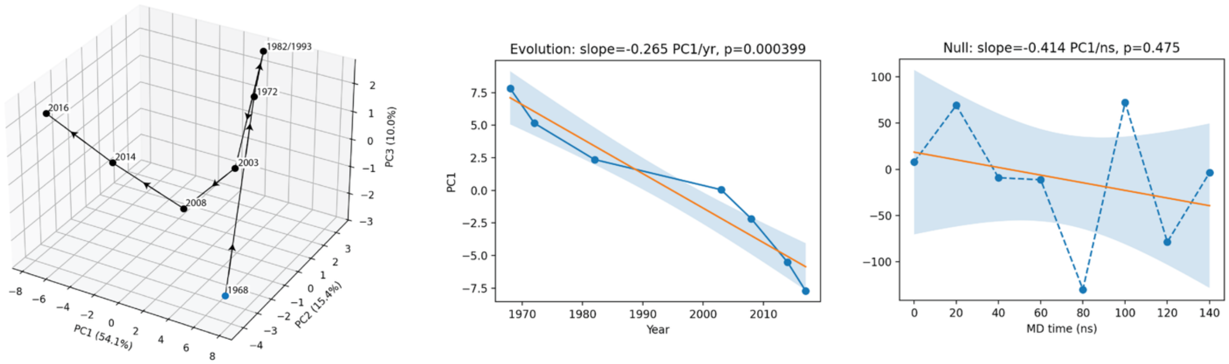


**Figure S3: Principal component analysis of *in silico* structural evolution of H3N2 NP from 1968 to 2016.** (*Left panel*) Three-dimensional PCA plot of the *in silico* NP structure evolution trajectory shows that PC1 explains 54.1% of the variance while PC2 and PC3 explain 15.4% and 10% respectively. Significant directional drift along the PC1 axis is illustrated along with an intermediate structural state in 1982/1993 that explores both PC2 and PC3 axes. PCA analysis of the backbone structure trajectory shows a significant ($p=0.0004$) evolutionary drift along the PC1 axis (*middle panel*) while the same analysis on the null trajectory shows an insignificant ($p=0.475$) fluctuation around equilibrium (*right panel*).

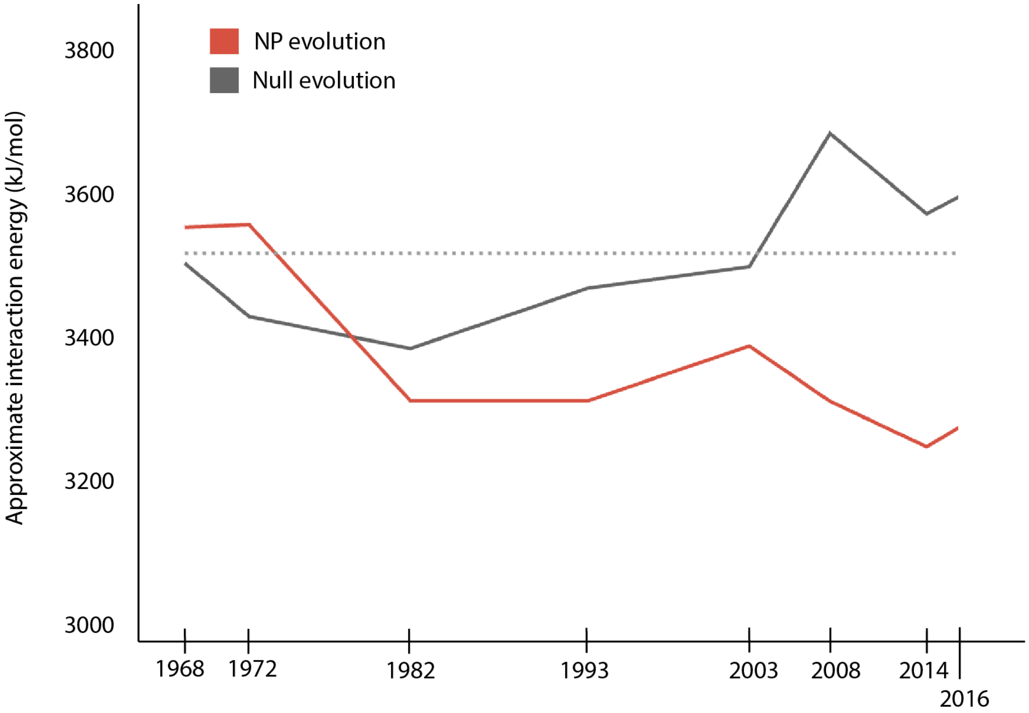


**Figure S4: Total internal interaction energy through MD simulation**. Total internal interaction energy (kJ/mol) of H3N2 NP model (red) compared to the null simulation (grey) which fluctuates around an equilibrium (dashed grey line).

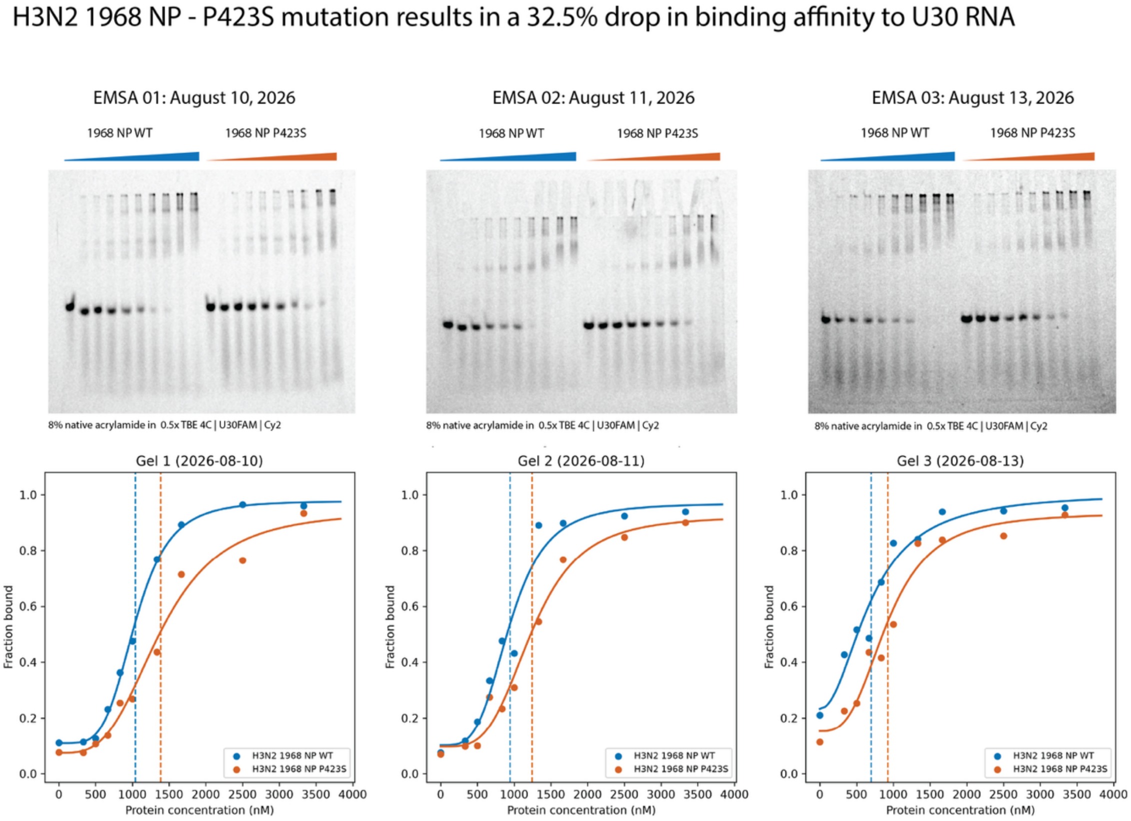


**Figure S5: EMSA replicates for the 1968 WT and the 1968 P423S NPs**.

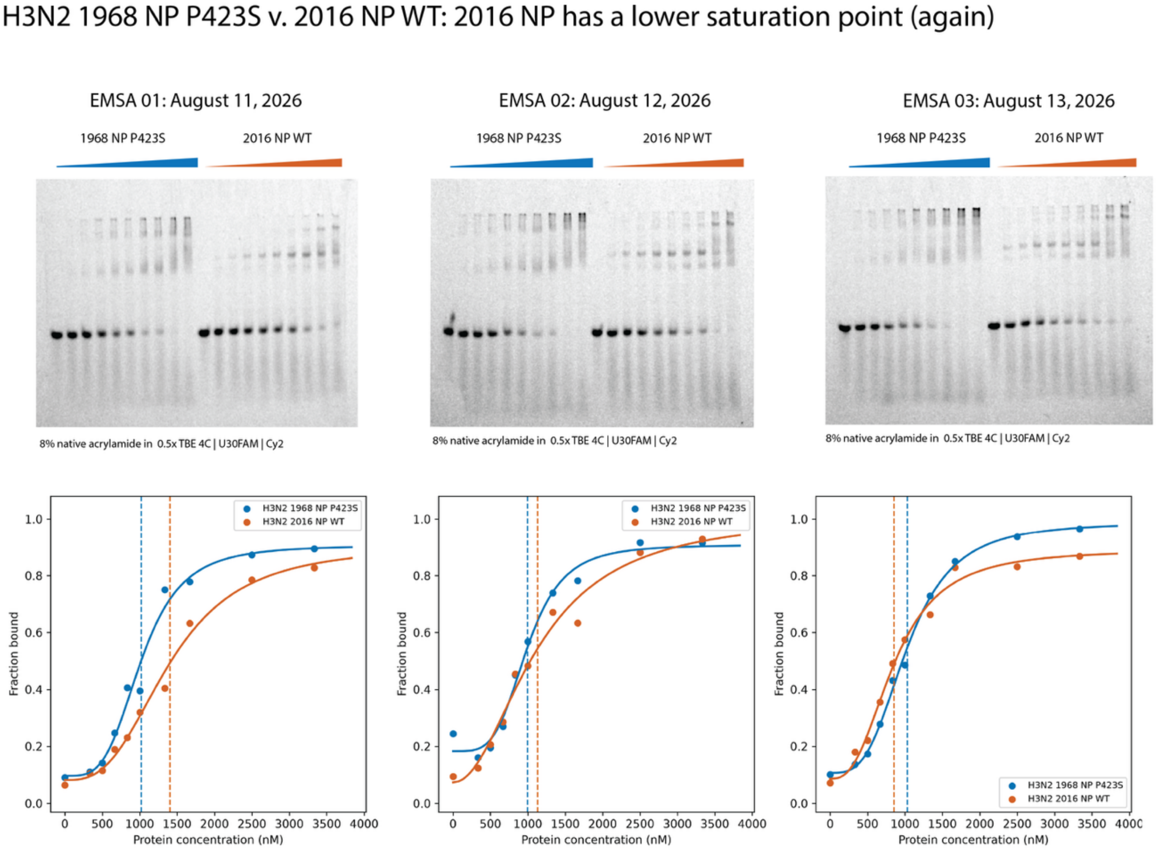


**Figure S6: EMSA replicates for the 1968 P423S and the 2016 WT NPs**.
